# Updated global maps and paleobotanical records of the oak sections (genus Quercus) provide additional insights into their history of diversification

**DOI:** 10.64898/2026.12.03.771002

**Authors:** Kristel van Zuijlen, Jan Borgelt, Thomas Denk

## Abstract

• Oaks (*Quercus spp*.) are among the most ecologically diverse and species-rich Northern Hemisphere tree genera. This success has been attributed to a history of sympatric parallel diversification and associated phylogenetic overdispersion, with distinct oak lineages co-occurring within communities more than expected. Investigating modern distributions of oak clades and their biogeographic history can provide additional insights into their history of diversification.

• We linked geographic occurrence records and bioclimatic variables in species distribution models for 262 oak species to estimate maps for each of the 8 oak sections. For each section we calculated occupancy within terrestrial biomes and Köppen-Geiger climate zones and estimated their Cenozoic ranges using the fossil record.

• Major oak clades have different biogeographic histories with contrasting patterns in New and Old-World oaks. The Cenozoic distribution of most sections in *Q.* subg. *Quercus* involved the entire Northern Hemisphere, whereas *Q.* subg. *Cerris* was always restricted to Eurasia. Modern regions with highest species richness reflect the younger (Neogene) evolutionary history of oaks.

• Our work supports the hypothesis of sympatric parallel diversification of oak clades during the Cenozoic. Additionally, our findings suggest long periods of allopatric diversification of clades that have a strongly overlapping range today.

## Introduction

Distribution maps are one of the primary tools to infer the history of life on Earth. A map showing where species live today contains clues about millions of years of evolution, extinction, migration, and geological change. For instance, distribution maps of plant taxa and biomes are essential for understanding global biodiversity patterns and anthropogenic impacts (Borgelt *et al*., 2022; Lyu *et al*., 2022). With the emerging science of plant biogeography, one of the earliest publications of maps depicting the geographical distribution of species was the atlas by Schouw (1824). Even earlier, major plant biogeographic regions had been depicted on maps (Ebach & Goujet, 2006). Today, advances in computational tools and growing data availability from large providers such as GBIF (www.gbif.org) facilitate the swift generation of distribution maps for thousands of species. Such maps are an important basis for shaping policies, informing conservation as well as restoration efforts, and educational purposes especially when used in combination with global climate and biome maps (e.g., Olson et al., 2001; Kottek et al., 2006; Peel et al., 2007; Dinerstein et al., 2017; Beck et al., 2018). In addition, complex information such as the distribution of diversity hotspots of infrageneric groups can be shown on maps and provide crucial information for nature conservation and restoration purposes.

During the last few decades, studies investigating the impacts of climate change on future distribution ranges of plant groups (e.g., Kelly & Goulden, 2008) also highlight the fact that plant distributions are not static but are continuously changing over time. Likewise, it has repeatedly been emphasized that historical factors such as the tectonic history of major land areas and the biogeographic history of plant and animal taxa are crucial for their present distribution and diversity in addition to modern climatic and other abiotic conditions (Latham & Ricklefs Robert E., 1993; Qian & Ricklefs, 2000; Mutke & Barthlott, 2005; McElwain, 2018; Van der Meersch *et al*., 2025).

Oaks, genus *Quercus* L., with 400–500 extant species (Denk *et al*., 2017a; Kremer & Hipp, 2020; Hipp *et al*., 2020) are among the most species-rich tree genera in the Northern Hemisphere. The genus comprises two subgenera, subg. *Quercus* which includes the most widespread species but with most of its diversity in the New World, and subgenus *Cerris* occurring in the Old World. Subgenus *Quercus* comprises five sections: *Lobatae*, red oaks (> 100 spp.); *Protobalanus* and *Virentes*, golden-cup oaks and Virentes oaks (ca. 5 and 7 spp., respectively); *Ponticae,* consisting of only two disjunct species; and section *Quercus*, white oaks (> 100 spp.). Subgenus *Cerris* comprises three sections: *Cyclobalanopsis*, cycle-cup oaks (> 100 spp.), and the less species-rich *Ilex*, holly oaks (ca. 36 spp.), and *Cerris*, cork oaks (ca. 13 spp.) (Denk *et al*., 2017a). The genus *Quercus* is ecologically very diverse, occurring in tropical, temperate, and Mediterranean settings as well as in swamp forests, well-drained forests and savannahs, and from lowlands to subalpine vegetation (Kremer & Hipp, 2020).

The eight extant sections exhibit strikingly uneven patterns of geographic distribution and species richness (Kremer & Hipp, 2020; Hipp *et al*., 2020). This disparity raises questions about the evolutionary and biogeographic processes that have shaped the present-day diversity of the sections and led to their contrasting levels of diversification.

Hence, adding information from the extensive fossil record of oaks to the presentation of modern distribution and biodiversity patterns in order to show the dynamic spatial development of oak sections and, potentially, different biogeographic histories of groups that are today sympatric, may contribute to answering these questions.

In the present paper, we first used species distribution models of most of the extant oak species to create section maps depicting gradients in species richness. Second, we quantified the presence of each section in different terrestrial biomes and Köppen-Geiger climate zones. Lastly, we compiled a large dataset of more than 550 revised fossil records of oaks to estimate deep time geographical and temporal distribution of oak sections. Based on this we discuss the benefit of integrating paleobotanical records and modern distribution, climate, and biome maps for understanding present-day patterns of tree species diversity and niche evolution.

## Methods

### Present-day distribution of oak sections

#### Occurrence data

We listed extant *Quercus* species accepted by Denk et al. (2017) for all oak sections, resulting in a starting list of 404 species (Table S1). For this list of species, we downloaded geographic occurrence data from GBIF (GBIF Occurrence Download, 2024) using the R package *rgbif* (Chamberlain *et al*., 2025), excluding records without coordinates and/or with geospatial issues. These records consist mainly of human observations, but also specimens from herbaria, among other record types. For each species, we retrieved its native regions from Plants of the World Online (POWO) using the R packages *taxize* and *rvest* (Chamberlain & Szöcs, 2013; Wickham, 2025). POWO follows the World Geographical Scheme for Recording Plant Distributions (WGSRPD; Brummitt, 2001), which includes four levels (Continents, Regions, Botanical Countries, and Basic Recording Units). We matched the retrieved WGSRPD units from POWO to their corresponding shapefiles at level 4, which are available from the Biodiversity Information Standards (TDWG) GitHub repository (TDWG, 2001). Following manual inspection of the native-range assignments, we removed one WGSRPD Level-4 unit each for *Q. robur* (ALT-OO; Altay, Russia) and *Q. macrocarpa* (ABT-OO; Alberta, Canada).

To match the temporal coverage of the environmental predictors, we filtered the occurrence records to retain only records collected from 1970 and onwards. Although large parts of the specimens housed in major herbaria were collected before 1970, by far the largest part of records on GBIF come from human observations, which were collected mainly after 1970. Records were further restricted to those located within the species’ native WGSRPD regions. Duplicate occurrence records falling within the same raster cell were removed, retaining only one record per cell. Only species with at least 10 occurrence records left after data cleaning were included in the modeling procedure. After filtering, 262 out of the 404 species were retained for modeling.

#### Species distribution modeling

We used maximum entropy modeling (Maxent) to generate spatial distributions for each of the remaining species. Maxent is a generative approach for ecological niche modeling, which predicts species distributions using presence-only and environmental data. It estimates probability distributions by finding the distribution of maximum entropy, i.e., most geographically uniform, given a set of constraints derived from environmental variables and georeferenced occurrence records (Phillips *et al*., 2006, 2017).

As environmental predictors we used CHELSA bioclimatic variables, a set of 19 biologically relevant climatic variables (Karger *et al*., 2017), downloaded in 30 arc seconds resolution and aggregated to 2.5 arc minutes (approx. 4.6 km at the equator) for computational efficiency. Because WGSRPD regions largely follow administrative boundaries, we defined an ecoregion-based modeling extent for each species. Native ecoregions were defined as all terrestrial ecoregions (Dinerstein *et al*., 2017) that intersected the species’ native WGSRPD regions. Hence, for each species we predicted its geographical distribution within their native ecoregions at 2.5 arc min. resolution.

To generate the models, we used the ENMevaluate() function from the R package ENMeval (Kass *et al*., 2021) with the cleaned occurrence records and bioclimatic data. Maxent requires background points for fitting response curves by contrasting the environmental conditions within the modeling area against the conditions found at presence locations. Background points (n = 10,000) were sampled randomly within native ecoregions. We applied all combinations (n = 31) of feature classes, which determine the shape of the response curves (i.e., out of linear, quadratic, hinge, product and threshold). To reduce model overfitting, we added four different regularization multipliers (i.e., 1, 2, 4 and 8), which determine the penalty for including variables or their transformations in the model, thus resulting in simpler models (Merow *et al*., 2013). We trained separate models for each combination of feature classes and regularization multipliers, resulting in 124 models per species. The performance of each model was assessed using k-fold cross validation. Folds were thereby defined using spatial block partitioning to account for spatial autocorrelation.

This splits the occurrence data at a longitudinal and latitudinal line, resulting in four bins of approximately the same number of occurrences.

#### Model selection

For each species, we selected the best performing model based on the average area under the receiver operating characteristics curve (AUC), the continuous Boyce index (CBI) and the 10^th^ percentile omission rate, all calculated on the left-out cross-validation folds. The receiver operating characteristics curve and the corresponding AUC are obtained by plotting recall (true positive rate, sensitivity) on the y-axis and the false positive rate on the x-axis the AUC is considered an important metric as it is a threshold-independent measure of overall model performance (Fielding & Bell, 1997). We calculated recall as the fraction of correctly predicted presence cells compared to all reference presence cells, and the false positive rate as the fraction of incorrectly assigned presence cells. The CBI is another threshold-independent measure of model accuracy suitable for presence-only based predictions (Hirzel *et al*., 2006). The omission rate is a threshold-dependent estimate of overfitting, with the 10^th^ percentile threshold setting the value that excludes the 10 percent of suitability points with the lowest predicted values (Radosavljevic & Anderson, 2014). As such, the best model per species was selected using a composite score based on the sum of AUC, CBI and 1 minus the 10th-percentile omission rate. In cases of ties, models with the lowest omission rate and subsequently the highest AUC were preferred. For transparency, we compiled species-level metadata for the best selected Maxent models for each species. These metadata include the respective oak section, number of native occurrence records retained after filtering, selected model settings, evaluation metrics, threshold values used for binary predictions, prediction extent, and percent contribution of each bioclimatic variable to the selected Maxent model.

#### Section maps

Species richness maps were generated separately for each *Quercus* section. For each section, we summed the predicted distribution cell by cell based on the best selected model for each of the retained species belonging to that section. The resulting maps represent the summed predicted suitability across species within each section. In addition, we produced GBIF-based occurrence outlines as visual reference of the documented native distribution of each section. For each section, native GBIF occurrence records were pooled across all species belonging to that section. Records were retained only if they fell within the species’ native WGSRPD regions. The pooled occurrence points were then rasterized to a coarser grid, converted to polygons and simplified as well as smoothed to produce an outline. These outlines were overlaid on the richness maps to indicate the approximate area covered by documented native occurrence records within each section. Further, based on these outlines we were able to identify obvious erroneous records for sections *Ponticae*, *Quercus* and *Ilex*, for which we tracked the GBIF id numbers and excluded those records from the data used in this study.

### Climate and biome classifications

To determine the contribution of climate zones and biomes to each of the oak sections’ geographic distributions, we retrieved Köppen-Geiger climate zones from Beck et al. (2018) at 1 km resolution and extracted biomes from the WWF Ecoregions shapefile (Dinerstein *et al*., 2017). We reprojected climate zones, biomes and section shapefiles to Mollweide (an equal-area projection) and intersected the sections with the climate zones and biomes to calculate the area of each intersected polygon. Unlikely climate zones (i.e., desert and polar) and biomes (flooded grasslands & savannas, mangroves, tundra) were removed from the calculations, as well as climate zones with fractions too small to print in the figure (i.e., 0.05% or less of the total cover per section). In addition, we overlaid the cleaned occurrence data of the modelled species with the Köppen-Geiger and biome polygons to extract the number of species per section and climate zone or biome class, excluding the same unlikely climate zones and biomes as with the area calculations. As such, we calculated section-level species richness per climate class or biome as the number of distinct species from a section occurring in a climate zone or biome after native-range filtering.

### Fossil information

To estimate the occurrence of the oak sections and document range shifts during their evolutionary history within different epochs of the Cenozoic (the past 66 million years [Ma]), we compiled a dataset of ca. 550 fossil occurrences representing several thousands of fossils and ranging in age from Eocene (56–33.9 Ma) to Pleistocene (2.58–0.0117 Ma) (Table S2, S3). For each fossil occurrence, we recorded information on fossil type (leaf, pollen, etc.), (sub)genus, (sub)section, species, source reference, systematic affinity, age, and reference for age determination, fossil site, modern-day coordinates of the fossil site, and biogeographic region.

By its nature, the fossil record is patchy and incomplete (Behrensmeyer *et al*., 2000). For this study, two aspects of preservation are crucial: (1) (in)completeness of time series and (2) (in)consistency in preservation over geological time. These may cause gaps and condensations due to different preservation potential in different environments. Generally, oaks are among the best preserved and most abundant macro and microfossils in the Cenozoic terrestrial plant record. Their leaves, even deciduous ones, are relatively resistant against microbial decay and its pollen, produced in large quantities and dispersed by wind, is very likely to be preserved in Cenozoic sediments. Further, leaf and pollen records combined represent both the local and regional environments due to great mobility of wind-dispersed pollen. Hence, given the relatively coarse temporal resolution employed in our study, there is a good chance that the fossil record of oaks quite accurately represents Cenozoic ranges of oak sections.

## Results

### Performance of species distribution models

Model performance across the 262 species for which distribution models were fitted was generally high (Fig. S2), with a mean validation AUC of 0.92 and a median AUC of 0.94 (interquartile range 0.90-0.96), with 99.2% of species achieving AUC ≥ 0.70 and 96.6% achieving AUC ≥ 0.80. The median validation CBI was 0.86 (interquartile range 0.80-0.91), while the median 10th-percentile omission rate was 0.12 (interquartile range 0.09-0.17).

Although performance varied among individual species and sections, these values indicate a generally strong cross-validated discriminatory performance across the fitted species distribution models (Fig S2).

### Updated sectional maps of oaks

Distribution and species richness maps for each of the *Quercus* sections are presented in Fig. 1 (*Quercus* subg. *Quercus*) and Fig. 2 (*Quercus* subg. *Cerris*). Within subgenus *Quercus*, section *Lobatae* ranges from northern Colombia in South America to New Brunswick in Canada (ca. 3°N–50°N) and extends to ca. 46°N along the Pacific coast. Its species richness peaks in the Mexican Sierra Madre Occidental, Sierra Madre Oriental, Sierra Nevada, and Sierra Madre del Sur (Fig. 1a). Section *Protobalanus* occurs in Western North America from ca. 25°N–45°N, with the highest species richness in northern Baja California and southern California (Fig. 1b). Section *Ponticae* (Fig. 1c) occurs disjunctly in Western North America (ca. 40°N–43°N) and Western Eurasia (coastal mountains of the eastern Black Sea, ca. 40°N–43°N, see inset). Section *Virentes* occurs in North and Central America centered on the Gulf of Mexico and southeastern North America, with the greatest species richness in Florida (Fig. 1d). The modern range of section *Quercus*, by far the largest of all oak sections, spans all of Eurasia (Fig. 1e). In North America and East Asia, it extends beyond 50°N, reaching beyond 60°N in Europe. Its species richness is highest in the Mexican Sierra Madre Occidental, Sierra Madre Oriental, Sierra Nevada, and Sierra Madre del Sur.

**Fig. 1.**
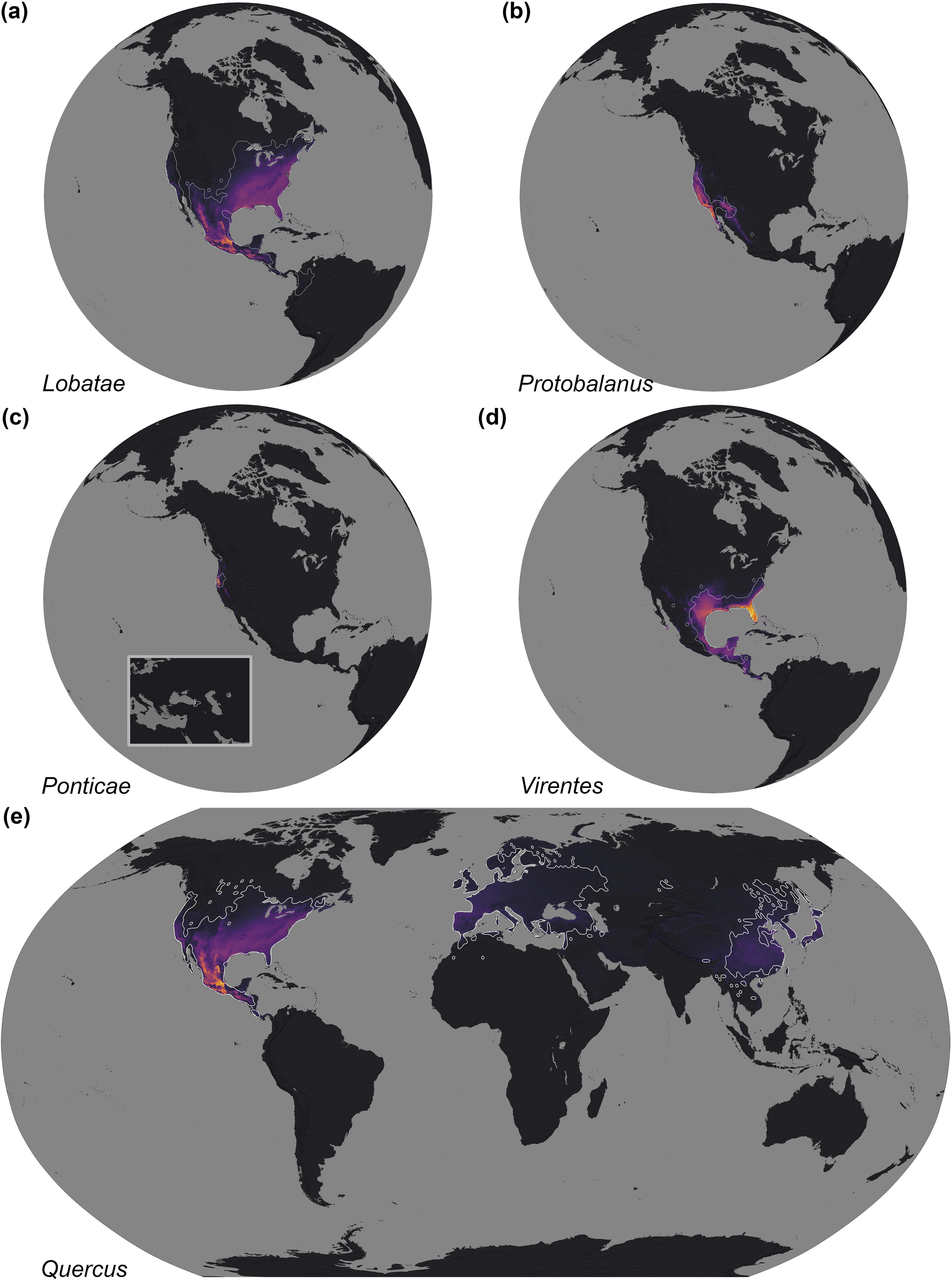
Spatial distribution maps indicating species richness for the sections within *Quercus* subgenus *Quercus*: sections *Lobatae* (a), *Protobalanus* (b), *Ponticae* (c), *Virentes* (d), and *Quercus* (e). For each sectional map, the colour gradient represents the number of retained species predicted to occur within the given section. Occurrence outlines in white are given as visual reference of the native distribution and indicate the approximate area covered by each section. Section *Ponticae* (c) consists of only two disjunct endemic species of which only *Q. sadleriana* had sufficient occurrence records to generate a model; the colour gradient in western North America therefore reflects the probability distribution of *Q.sadleriana*, while the occurrence outline in western Eurasia reflects the other species in the section, *Q. pontica*.

**Fig. 2.**
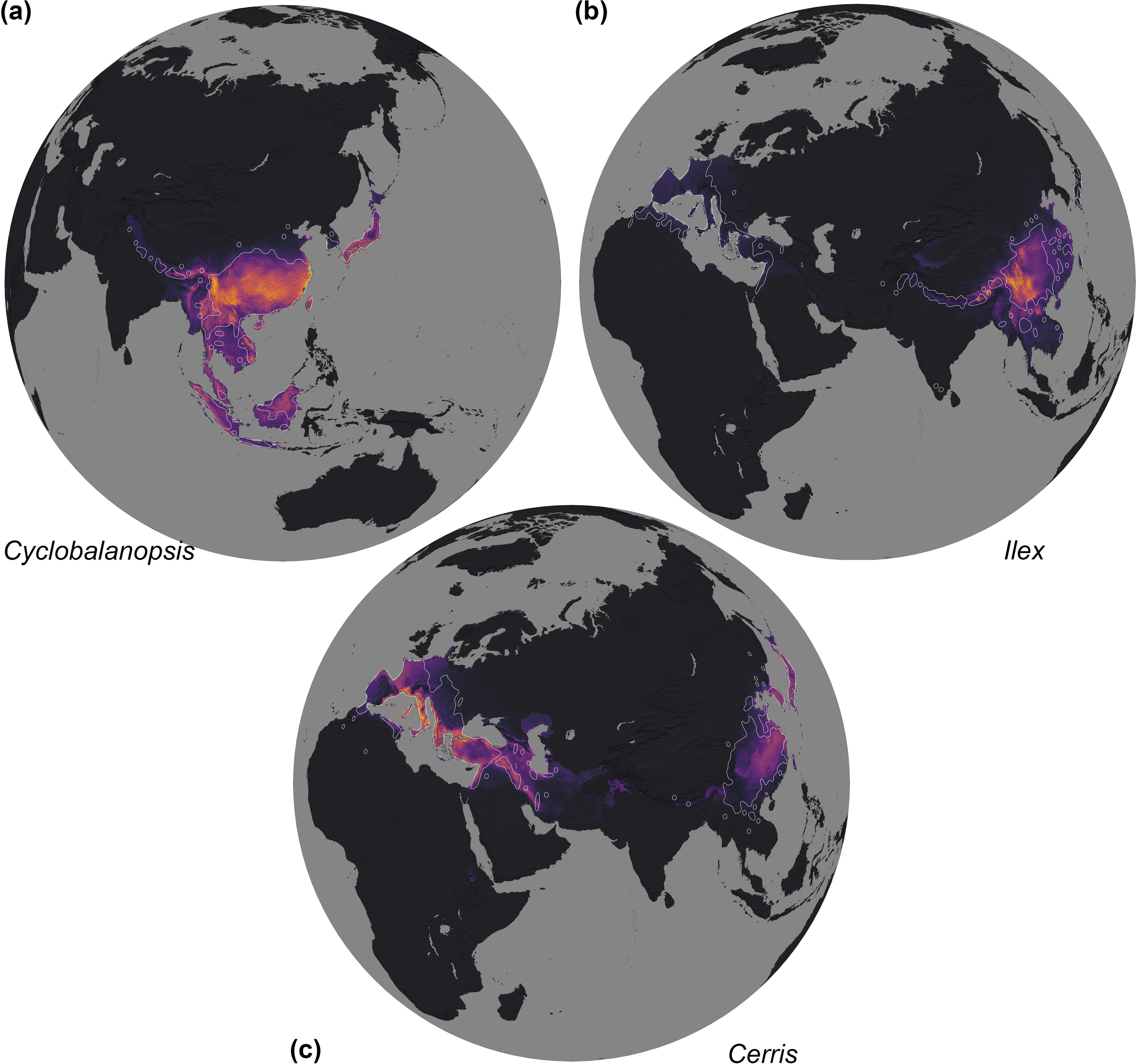
Spatial distribution maps indicating species richness for the sections within *Quercus* subgenus *Cerris*: sections *Cyclobalanopsis* (a), *Cerris* (b), and *Ilex* (c). For each sectional map, the colour gradient represents the number of retained species predicted to occur within the given section. Occurrence outlines in white are given as visual reference of the native distribution and indicate the approximate area covered by each section.

Within subgenus *Cerris* (Fig. 2), section *Cyclobalanopsis* ranges from the Himalayas to East and Southeast Asia, extending beyond 40°N in the north and 8°S in the south. Its species richness peaks in western China and Indochina with the Hengduan Mountains being a major diversity hotspot (Fig. 2a). Section *Ilex* occurs in East and Southeast Asia, south of the Himalayas, and around the Mediterranean Basin, with the highest species richness in Yunnan and Sichuan, including the Hengduan Mountains (Fig. 2b). Section *Cerris* is distributed in East Asia (to ca. 43°N) and Western Eurasia (to ca. 50°N), with the highest species richness occurring north of the Mediterranean Basin and in the Near East (Fig. 2c).

Globally and across the whole *Quercus* genus, the highest species richness occurs in Western China and Indochina (section *Cyclobalanopsis*) and in Mexico (sections *Quercus* and *Lobatae*).

### Köppen-Geiger climate types and biome coverage of oak sections

Within subgenus *Quercus*, section *Lobatae* has its largest distribution in cold (*Dfb*, *Dfa*) and humid temperate (*Cfa*) climates, while arid (*B*) and tropical (*A*) climates account for much less of its distribution (Fig. 3a). Combined, *Lobatae* has the second largest geographic range of all oak sections (Fig. 3b). In contrast, its species richness is highest in temperate (*Cw*, *Cf*) climates, followed by equatorial (*A*) and arid (*B*) climates, while species richness is negligible in *D* climates (Fig. 4a, Fig. S1). Section *Protobalanus* has its largest geographic range in summer-dry *Csa* and *Csb*, and in arid *BSk* and *BSh* climates (Fig. 3a). Species richness is highest in arid (*B*) and in temperate and cold, summer-dry (*Cs*, *Ds*) climates (Fig. 4a).

**Fig. 3.**
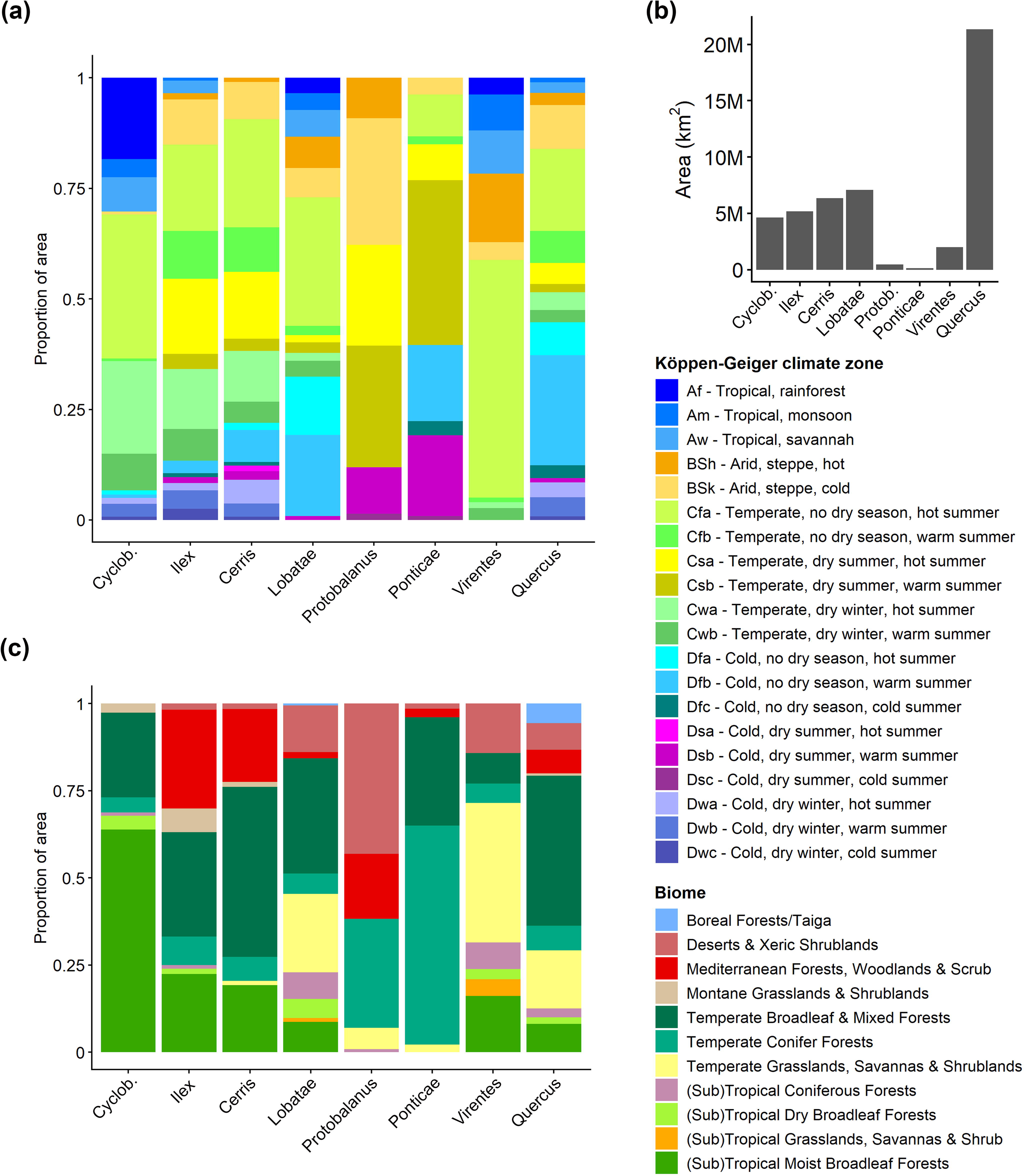
Distribution of Köppen-Geiger climate (a,b) and biome (c,d) classifications for each of the *Quercus* sections. Total area (km^2^) (a) and proportions of area in km^2^ (b) in different Köppen-Geiger climate zones and total area (km^2^) and proportions of area in km^2^ for different biome classifications. Colour coding in (b) and (c) corresponds to the corresponding figures in Beck *et al*., 2023 and Dinerstein *et al*., 2017, respectively.

**Fig. 4.**
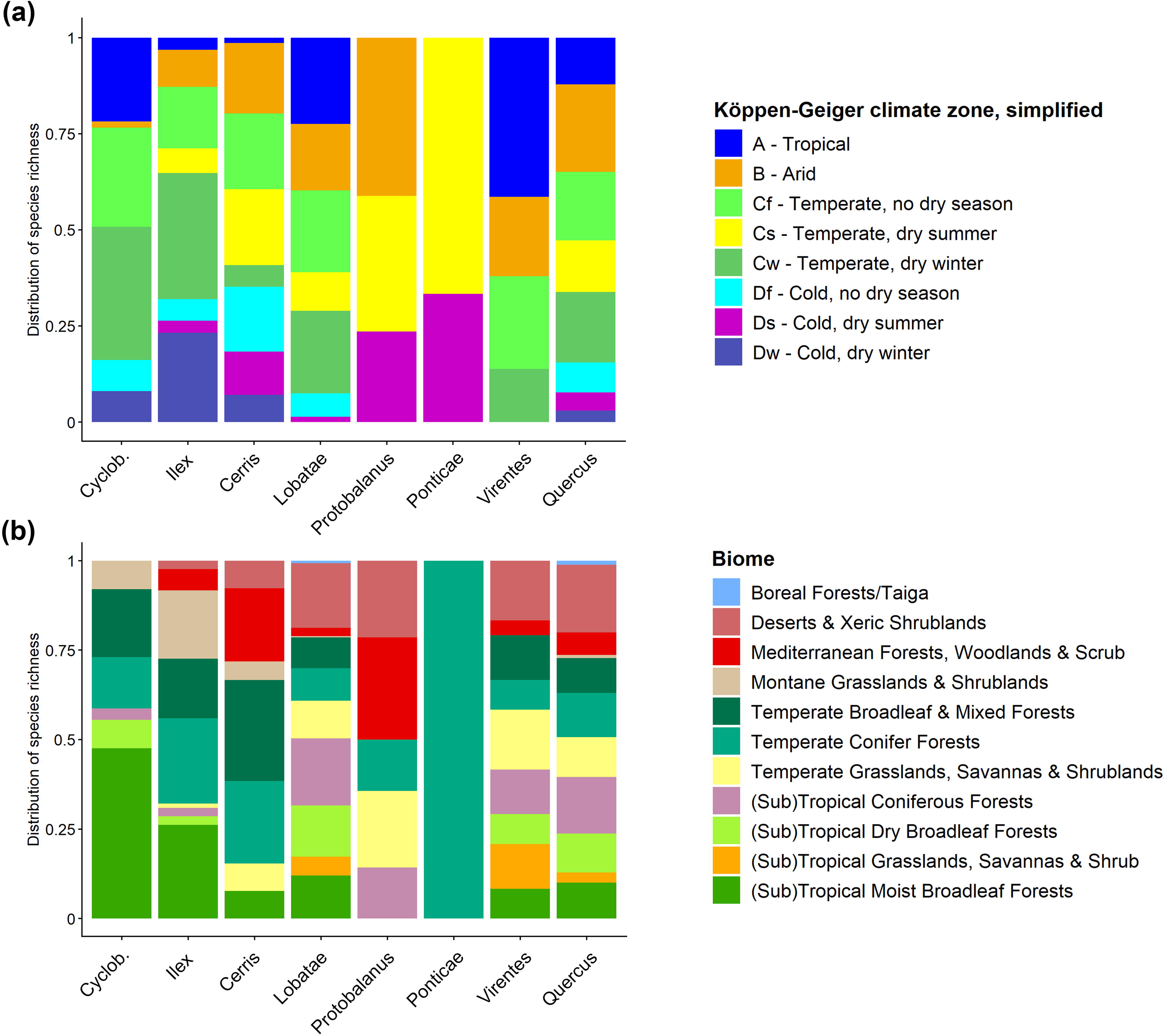
Distribution of species richness per *Quercus* section per Köppen-Geiger climate (simplified; a) and biome (b) classification. For easier interpretation, Köppen-Geiger climate zones are merged to a simplified system (A, B, Cf, Cs, Cw, Df, Ds, and Dw); Note that species may occupy more than one climate zone or biome, therefore the height of the coloured bars are proportional to the total of species counts per climate zone/biome per section, not the total no. of species per section. Colour coding in (b) and (c) corresponds to the corresponding figures in Beck *et al*., 2023 and Dinerstein *et al*., 2017, respectively.

Section *Ponticae* has its largest geographic range in summer-dry Mediterranean climate with warm summers (*Csb*) and in cold climates (*D*) (Fig. 3a). *S*ection *Virentes* has its largest geographical range in humid temperate (*Cfa*) and in equatorial (*A*) and arid steppe (*BSh*) climates (Fig. 3a). Species richness is greatest in the humid subtropical (*Cfa*) and in the equatorial (*A*) and arid (*BSh*) climate zones (Fig. 4a). Section *Quercus*, by far the section with the largest geographical range (Fig. 3b), has its largest range in cold (*Dfb*) and humid temperate (*Cfa*) climates, while arid (*B*) and equatorial (*A*) climates account for much less of its distribution (Fig. 3a). Its greatest species richness occurs in temperate (*C*) and arid (*B*) climates (Fig. 4a).

In subgenus *Cerris*, section *Cyclobalanopsis* occurs in warm temperate (*Cf* and *Cw*), as well as in equatorial (*A*) climates (Fig. 3a). Species richness peaks in *Cw* and (less so) in *Cf* climates, as well as in equatorial (*A*) climates (Fig. 4a). In contrast, section *Ilex* has its largest geographical range in cold (*D*) and temperate (*C*) climates, while it is rarely occurring in equatorial (*A*) climates (Fig. 3a). It is most species-rich in monsoon influenced (*Cw*) and in cold (*D*) climates (Fig. 4a). Section *Cerris* is represented in several zones of temperate (*C*) and cold (*D*) climates, while arid (*B*) and equatorial (*A*) climates account for a smaller part of its distribution (Fig. 3a). This section has its highest species richness in temperate (*C*, humid and summer-dry variants), in arid steppe (*BSk*), and in cold (*Dfb*) climates (Fig. 4c).

Within subgenus *Quercus*, section *Lobatae* predominantly occurs in the temperate broadleaf and mixed forests (*TBMF*) biome, but is also widely distributed in the temperate grasslands, savannas and shrublands (TGSS) biome, and in the deserts and xeric shrublands (*DXS*) biome (Fig. 3c). It is most species-rich in the tropical and subtropical coniferous forests (*TSCF*) biome and it transitions into the tropical and subtropical dry broadleaf forests (*TSDBF*) biome as well as in *DXS* (Fig. 4b). Section *Protobalanus* is characteristic of the Mediterranean forests, woodlands, and scrub (*MFWS*) biome and *DXS* with minor contributions to *TGSS* and *TSCF* biomes (Fig. 3c). Species richness peaks in *MFWS* and *DXS*. Section *Ponticae* is represented in the temperate conifer forests (*TCF*) and the *TBMF* biomes (Fig. 4b). Section *Virentes* occurs mainly in *TGSS*, tropical and subtropical moist broadleaf forests (*TSMBF*), and *DXS* biomes as well as in the tropical and subtropical grasslands, savannahs and shrublands (*TSGSS*) biome. (Fig. 3c) It is most species-rich in *TGSS* but also in a range of other biomes (Fig. 4b). Finally, section *Quercus* occurs in similar biomes as section *Lobatae* but extends more northward into the boreal forests and Taiga (*BFT*) biome (Fig. 3c). It is most species-rich in the *TSCF* and in the *DXS* biomes (Fig. 4b).

In subgenus *Cerris*, all sections are widely distributed in the *TBMF* and *TSMBF* biomes with section *Cyclobalanopsis* more prominently distributed in the latter, while sections *Ilex* and *Cerris* characteristically occur also in the Mediterranean *MFWS* biome. All three sections also occur in the montane grasslands and shrublands (*MGS*) biome and the *TGSS* and *TCF* biomes (Fig. 3c). For *Cyclobalanopsis*, species richness is highest in TSMBF, while *Ilex* and *Cerris* have a higher species richness in the temperate biomes (*TBMF* and *TCF* combined, Fig. 4c). Section *Cerris* also has a relatively high species richness in the Mediterranean biome (*MFWS*, Fig. 4c).

### Spatial evolution of oak sections through the Cenozoic

To reconstruct the geographical and temporal evolution of oaks in Eurasia and North America, we compiled ca. 550 fossil records of oaks (Table S2-3). The earliest record of the genus might be represented by oak-like pollen described from Austria, Central Europe, from the Paleocene/Eocene boundary (Hofmann, 2010). Due to the patchiness of the fossil record of the oak lineage during this time no biogeographic patterns can be reconstructed. To understand the spatial evolution of *Quercus* subgenera and sections, fossil records showing subgenus/section diagnostic synapomorphies are required; such records become relatively frequent in Eocene strata and persist into the Quaternary (Table S2-3).

In *Quercus* subg. *Quercus*, the Cenozoic range of section *Lobatae* differs markedly from its modern range (Fig. 5). During the early and middle Eocene, this section is known from leaf remains and dispersed pollen in western North America and Greenland (MacGinitie, 1941; Cassel *et al*., 2012; Grímsson *et al*., 2016), and the Russian Far East (Naryshkina & Evstigneeva, 2020) suggesting crossing of the Bering Land Bridge during the early Eocene. Later during the Eocene, unambiguous records of flowers with *in situ* pollen occur in Europe (Baltic amber; Sadowski et al., 2020) indicating crossing of the North Atlantic land bridges. Leaf fossils from the late Eocene of Central Asia suggest a further range expansion during this time (Makulbekov, 1972). During the Oligocene and Neogene, *Lobatae* occurred across North America and in western Eurasia (e.g., Jähnichen, 1966; Barrón et al., 2017), where it had Pliocene refugia in Italy, Spain and Portugal (Vieira *et al*., 2023).

**Fig. 5.**
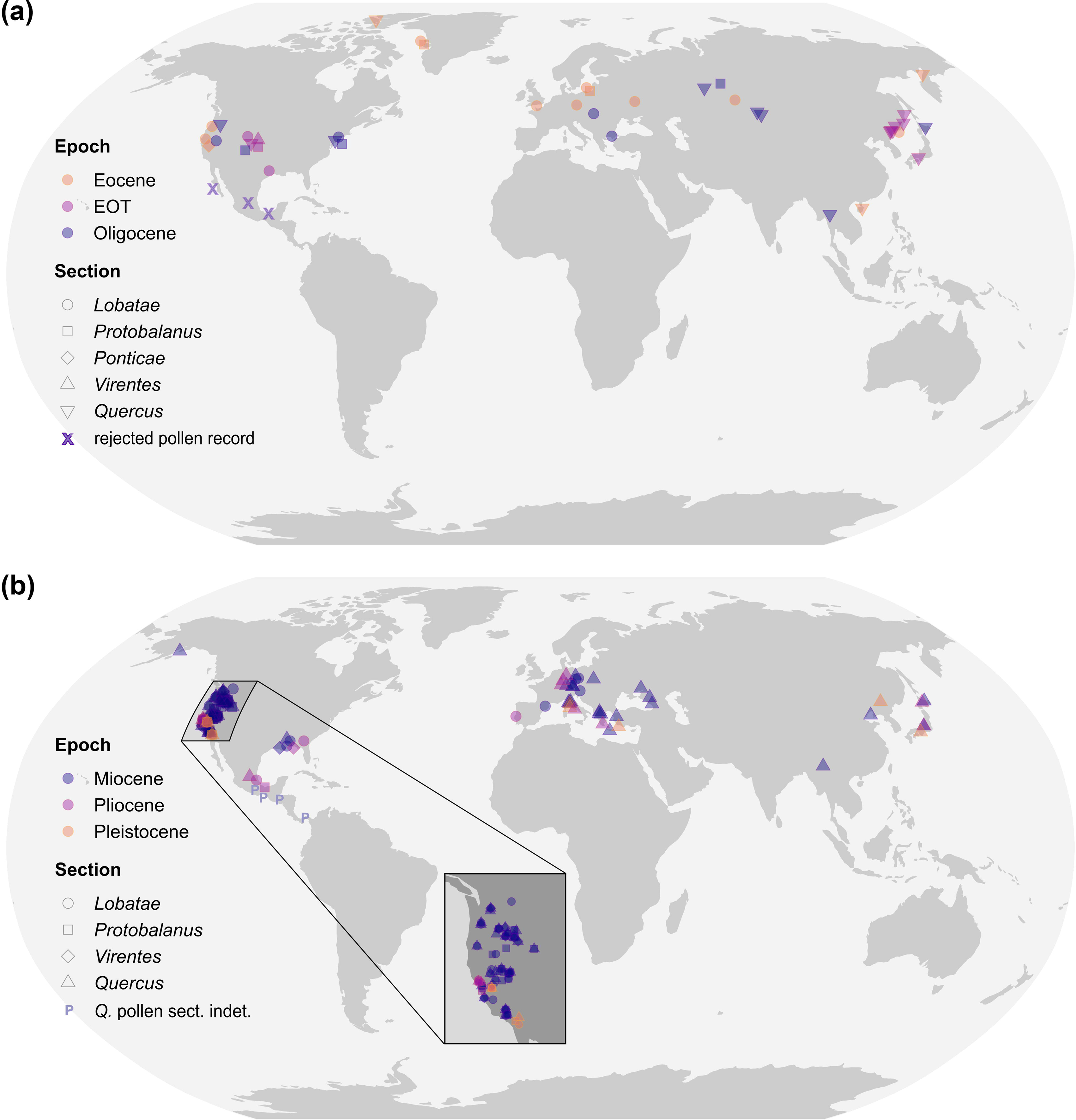
Fossil occurrences of *Quercus* subgenus *Quercus* from the Paleogene (Eocene-Oligocene, ca. 56-23 Ma) (a) and Neogene-Quaternary (Miocene-Pleistocene, ca. 23-0.01 Ma) (b). different colours and symbols indicate epoch and section, respectively. Note that some manual edits were made to the final figures, i.e., spacing out of overlapping symbols to improve readability, and the addition of signs to highlight uncertainty.

Similarly, section *Protobalanus* also had a much wider distribution in the Paleogene versus the Neogene and today. Scattered Eocene and Oligocene records include Greenland and the Baltic Amber (middle and late Eocene; (Grímsson *et al*., 2016; Sadowski *et al*., 2020), western and eastern North America, and Siberia (early and late Oligocene; Bouchal et al., 2014; Prader et al., 2020; Denk et al., 2021; Fig. 5a). In contrast, *Protobalanus* was confined to Pacific and interior North America during the Miocene and to Pacific North America since the Pliocene (Fig. 5b).

The fossil records of sections *Ponticae* and *Virentes* are sparser and generally more difficult to interpret as these sections cannot be distinguished from section *Quercus* by their pollen morphology. We consider a single leaf record from the Eocene Chalk Bluffs of California as possibly representing the *Ponticae* lineage (*Quercus nevadensis* Lesqu.; Figs. 5a, S3a) but we note that this record also shares morphological similarities with other genera in the *Fagaceae* family, i.e., *Lithocarpus* and *Notholithocarpus*. Other records, previously compared to *Q. pontica* K.Koch from late Eocene deposits of Central Asia (Iljinskaja, 1991) might belong to section *Quercus*. Section *Virentes* appears to be present in the Florissant Beds of Colorado roughly coinciding with the Eocene-Oligocene Transition (EOT, ca. 34 Ma; (MacGinitie, 1953) Figs. 5a, S3b). Leaf remains assigned to the section share diagnostic characters of secondary venation and tooth morphology and distribution along the leaf blade. The Neogene range of *Virentes* comprised Pacific, interior, and Atlantic North America.

The earliest fossil records of white oaks, section *Quercus* are of middle Eocene age (45 Ma) and considerably younger than those of *Lobatae* (Fig. 5a). They comprise the Canadian and Far East Arctic. Since there is no indication for a crossing of the North Atlantic land bridges during the Paleogene despite very dense sampling (Grímsson *et al*., 2016; Sadowski *et al*., 2020; Zetter *et al*., 2024), range extension in the Arctic regions most likely happened via the Bering Land Bridge. White oaks expanded their range into South China (Hainan) and Central Asia during the later Eocene (Iljinskaja, 1991; Hofmann, 2010). Based on the fossil record, white oaks would not have crossed the North Atlantic before the Neogene, while they would have crossed the Bering Land Bridge multiple times. During the EOT (Zachos *et al*., 2001; Westerhold *et al*., 2020) deciduous white oaks radiated at mid latitudes in the Far East (e.g., Tanai & Uemura, 1994) while leathery or sclerophyllous white oaks thrived in Pacific North America (MacGinitie, 1953; Bouchal *et al*., 2014). Deciduous white oaks appear in North America and western Eurasia first during the Miocene (23–5.3 Ma; Fig. 5b; Table S2).

Oaks appear not to have migrated into Mexico before the Miocene when regional uplift and volcanism led to the formation of modern landscapes and temperate and tropical vegetation occupied different vertical vegetation zones (Graham, 2010; Ferrari et al., 2012; Fig. 5ab; Table S3). Paleobotanical records from older strata (Early Miocene and Oligocene) of Mexico and Central America are usually lacking *Quercus* (Table S2). In addition, several studies mentioned or described *Quercus* pollen from Oligocene localities across Mexico (Baja California Sur: Galván-Escobedo et al., 2017; Ramírez-Arriaga et al., 2021); Puebla: (Martínez-Hernández & Ramírez-Arriaga, 1999, 2006); Chiapas: (Biaggi, 1978). The figured pollen grains however do not correspond to oak pollen (Table S3). Mentioning of oak pollen appearing from Oligocene onwards in Mexico in later work is therefore misleading (e.g., (Chavez & Rzedowski, 1993; Cevallos-Ferriz *et al*., 2012). A peculiar case is the Middle Miocene Mint Canyon flora of South California (Axelrod, 1940). Due to plate movement during the Cenozoic, several land fragments associated with the Pacific Plate were carried northwards and accreted onto the coast of the western United States. Some of these contain fossil floras, which originally were part of the coastal community of northwestern Mexico and species lists for the Mint Canyon flora of South California actually record the Miocene vegetation of northwestern Mexico (Graham, 2010: p.61).

*Quercus* subgenus *Cerris*, the cork oak alliance, most likely never occurred outside Eurasia despite several records from the Cenozoic of North America (Manchester, 1994; see also Barrón et al., 2017: p. 53) (Fig. 6a). Section *Cyclobalanopsis* is known from early Eocene strata in the Far East (Naryshkina & Evstigneeva, 2020); by the middle to late Eocene this section had become fairly diverse in South China and entered south-eastern Tibet (Fig. 6a; Table S2). Exquisitely preserved male inflorescences with *in situ* pollen from the late Eocene Baltic Amber deposits further suggest that section *Cyclobalanopsis* had migrated to Europe by that time (Sadowski *et al*., 2020). By the Oligocene and Miocene, *Cyclobalanopsis* had achieved a distribution similar to their modern range in the Himalayas and East and Southeast Asia. In addition, records from the Miocene and Pliocene of Europe indicate that they maintained a pan-Eurasian distribution until the late Neogene (Grímsson *et al*., 2016; Vieira *et al*., 2023) (Fig. 6b).

**Fig. 6.**
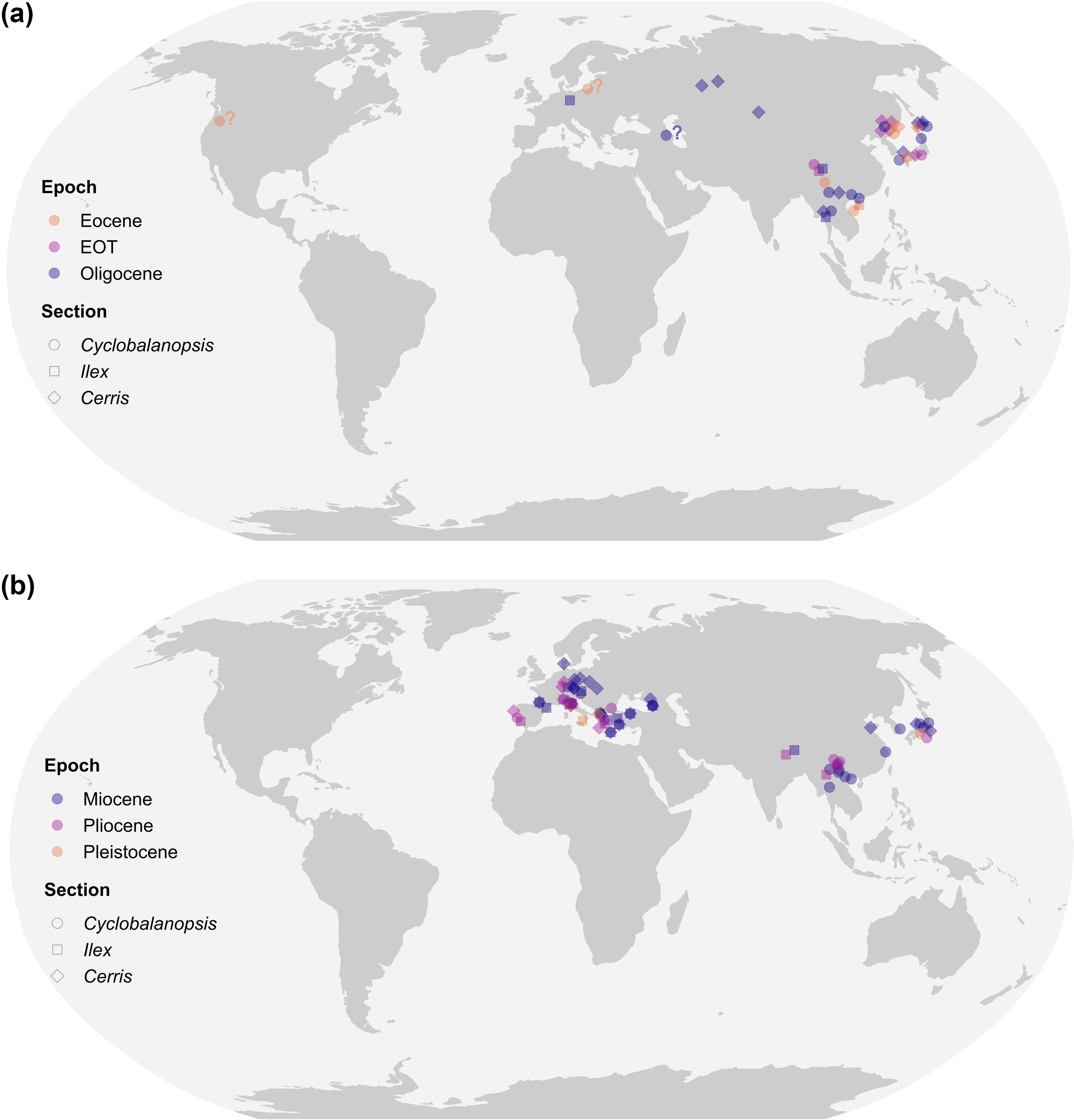
Fossil occurrences of *Quercus* subgenus *Cerris* from (a) the Paleogene (Eocene, Eocene-Oligocene Transition (EOT), and Oligocene; ca. 56-23 Ma) and (b) the Neogene-Quaternary (Miocene, Pliocene, and Pleistocene; ca. 23-0.01 Ma). Different colours and symbols indicate epoch and section, respectively. Note that some manual edits were made to the final figures, i.e., spacing out of overlapping symbols to improve readability, and the addition of signs to highlight uncertainty.

The oldest known record of section *Ilex*, the holly oaks, is pollen from the early Eocene of the Far East (Naryshkina & Evstigneeva, 2020) (Fig. 6a). This is followed by a southward range extension into South China (Hofmann, 2010) during the middle Eocene and diversification in Southeastern Tibet during the latest Eocene, Oligocene and Neogene (Su *et al*., 2019; Chen *et al*., 2021). Holly oaks arrived in Western Eurasia in the Oligocene and radiated there during the Neogene (Denk *et al*., 2017b) (Fig. 6b).

Similar to the previous two sections, also section *Cerris*, the cork oaks, has its oldest fossil record in the early Eocene of the Russian Far East (Naryshkina & Evstigneeva, 2020) (Fig. 6a). While records from the later parts of the Eocene are sparse, a major diversification of cork oaks happened during the EOT (ca. 35-34 Ma, in the Far East; (Tanai & Uemura, 1994). This diversification included leaf morphologies that are currently confined to western Eurasian species of section *Cerris* und did not persist in East Asia after the Oligocene (Table S2). Cork oaks migrated to Western Eurasia during the Oligocene with the oldest pollen records of this section from Europe dating to the Oligocene-Miocene boundary (Kmenta, 2011) (Fig. 6ab). No records of cork oaks are known from Tibet before the Miocene, but late Eocene and Oligocene leaf and pollen records are known from Central Asia and Siberia (Averyanova & Xing, 2020; Denk *et al*., 2021), suggesting that this section migrated westwards north of the Himalayas-Tibet Plateau (Fig. 6ab).

## Discussion

### Section distribution maps, Köppen-Geiger climate zones and terrestrial biome occupancy

The classification of *Quercus* into two subgenera with eight sections considers morphology, phylogenetic relationships and evolutionary history (Denk *et al*., 2017a). Our study, providing updated distribution maps of the oak sections, discovers a previously undocumented pattern in the distribution of species richness hotspots across the eight sections. Remarkably, modern species richness hotspots of the sections are largely distinct and do not overlap except for the section-pairs *Lobatae* and *Quercus* on the one hand and *Cyclobalanopsis* and *Ilex* on the other. Considering the oak sections as a proxy for different phylogenetic groups, this finding corresponds to global phylogenetic diversity being more evenly distributed and covering more regions than species diversity (Tietje *et al*., 2023).

Section-specific climate zone and terrestrial biome coverage shows a disparity between the climate zones and terrestrial biomes representing the greatest proportion of area and those with the highest species richness per section. For example, *Cyclobalanopsis* covers large areas in tropical and humid temperate climates but has its greatest species richness in temperate monsoon climates. Section *Ilex*, including the iconic Mediterranean species, has unsurprisingly its widest distribution in temperate to Mediterranean climates and biomes, yet its species richness is comparatively low in Mediterranean and surprisingly high in cold and monsoonal temperate climates and biomes. This latter finding is reflecting a secondary radiation into alpine environments (Jiang *et al*., 2019). Section *Lobatae* has its largest geographic range in cold and humid temperate climates, while its species richness peaks in temperate, followed by tropical and arid climates, but is negligible in cold climates. This suggests both niche shifts into cold, tropical, and arid climates, whereby only the latter two resulted in high species richness for *Lobatae*. This appears to be part of a larger macroevolutionary pattern involving relatively frequent climatic and ecological niche shifts in oaks and other woody and herbaceous plant groups (Donoghue & Edwards, 2014; Jiang *et al*., 2019; Folk *et al*., 2019; Sun *et al*., 2020; Denk *et al*., 2023).

### Integrating modern evidence with estimated paleomaps

A further key finding of our study is that ranges of several oak sections have markedly shifted during their evolutionary histories. This is particularly compelling in section *Protobalanus* with a modern endemic distribution in western North America. In contrast, during its early evolutionary history, *Protobalanus* was present both in western and eastern North America, in Greenland, northern Europe, and Siberia. This Paleogene range would have involved intercontinental migration across the North Atlantic. Eocene ancestors thrived in mesic Arctic forests (Basinger *et al*., 1994; Bouchal *et al*., 2024) before moving into Mediterranean and arid environments (Bouchal *et al*., 2014). Similar range expansions during the Cenozoic are recorded for section *Lobatae,* which involve intercontinental crossings both across the North Atlantic land bridges and the Bering Land Bridge. For section *Quercus*, we document a range expansion via the Bering Land Bridge during the Paleogene, whereas intercontinental crossing via the North Atlantic land bridges only occurred during the Neogene.

Based on the oldest fossil records of the major oak sections, most groups evolved in a temperate to subtropical, fully humid climate (warm *Cfa* Köppen-Geiger climate type; McIntyre, 1991; Wolfe, 1994a,b; Wilf et al., 1998; Scotese et al., 2021; Bondarenko & Utescher, 2022, 2025; Bouchal et al., 2024; Table S2-3). This climate niche is entirely lost in *Protobalanus* and, possibly, *Ponticae*. Both occur today in summer-dry warm to cold climates plus arid climates in *Protobalanus* (*Cs*, *Ds*, *B* climates). Compelling patterns of climate niche shifts are also seen, for example, in *Cyclobalanopsis* and *Lobatae* (modern hotspots of species richness in subtropical *Cw* and tropical *A* climates), *Ilex* (shifts into *Cw* and cold *D* climates), and *Cerris* (shifts into cold, *D*, Mediterranean, *Cs*, and arid, *B*, climates). Similar niche shifts, away from the original biomes, is seen in the distribution of species richness in present-day terrestrial biomes. Present-day distribution ranges and their corresponding climate zones and biomes thus demonstrate substantial climate niche evolution in most oak sections. At least in some cases, niche shifts associated with mega-diversifications appear to be related to young (Neogene) radiations of intersectional clades. Prime example are the shifts of *Lobatae* and *Quercus* into dry and tropical environments in Mexico and of *Cerris* and *Ilex* into summer-dry Mediterranean climates (*Cs*) in the Mediterranean Basin (Figs. 5b,6b).

The global fossil record of oaks further suggests that for some sections, present-day sympatric distribution ranges do not result from a common biogeographic history. Most prominent examples are *Lobatae* and *Quercus* in North America and *Ilex* and *Cerris* in Western Eurasia. The fossil record suggests that *Quercus* and *Protobalanus* might have evolved from a *Lobatae*-like ancestor when *Lobatae* had already diversified since around 10 million years (Table S1; Hipp et al., 2020). Section *Lobatae* had achieved a western North American – East Asian distribution by the Ypresian (56–48 Ma) – most likely involving crossing the Beringian Land Bridge, a circumpolar distribution by the middle Eocene (ca. 45 Ma) – now also crossing the North Atlantic land bridges, and was distributed across Eurasia and North America by the late Eocene (37.7–33.9 Ma). In contrast, section *Quercus* is known from middle (earliest 45 Ma) and late Eocene strata in the Arctic (Axel Heiberg Island and Kamchatka), while there is no fossil record of section *Quercus* from mainland North America until the EOT (ca. 34 Ma). During the EOT, fossil evidence points to strong ecological differentiation in white oaks in western North America (sclerophyllous, (sub)evergreen) and East Asia (deciduous; (Tanai & Uemura, 1994; Bouchal *et al*., 2014), with some lineages of section *Quercus* evolving in sympatry with *Lobatae* in western North America. Thus, there might have been long phases of independent evolution between sections *Lobatae* and *Quercus* before they continued evolving and diversifying in sympatry.

In analogy, species of sections *Quercus* (western Eurasian roburoid clade; cf. Hipp et al., 2020), *Cerris* and *Ilex* frequently grow in sympatry in the warmer parts of western Eurasia (e.g., U urlu et al., 2012; Kavgacı et al., 2021). The evolutionary histories of these sympatric clades differ markedly: modern species of section *Quercus* might have colonized western Eurasia from North America via the North Atlantic land bridges during the Neogene (Hipp *et al*., 2020); *Cerris* clearly reached western Eurasia from East Asia via Siberia (northern route) during the Paleogene and Neogene (Denk *et al*., 2023), and *Ilex*, also migrating from East Asia, arrived via a southern route, south of the Himalayas (Jiang *et al*., 2019). This largely independent evolution of the main oak lineages in western Eurasia is reflected in their general distribution. In Turkey, section *Quercus* species occur mainly in the Euro-Siberian region and Euxine province, *Cerris* mainly in the Irano-Turanian region, and *Ilex* in the Mediterranean region (U urlu *et al*., 2012). Nevertheless, at local scale, up to six or more species belonging to different sections occur sympatrically.

### Evolutionary synthesis

Previous work based on molecular phylogenies from modern species has emphasized the sympatric parallel diversification of red and white oaks (Cavender-Bares *et al*., 2018; Cavender-Bares, 2019) as a key for understanding phylogenetic overdispersal of these oaks in extant forest communities in temperate North America. Thus, it has been suggested that from the middle Eocene onwards red and white oaks radiated sympatrically and in parallel on either side of the Rocky Mountains (Hipp *et al*., 2018; Cavender-Bares *et al*., 2018; Cavender-Bares, 2019) and that this process continued and intensified during the Neogene.

We propose a slightly altered scenario based on the modern and fossil distribution maps presented here and the narrative from the oak fossil record. The fossil record suggests that prolonged allopatric diversification early in the evolutionary history of the oak sections may have provided the conditions necessary for their later parallel diversification in sympatry. Extended geographic isolation would have allowed lineages to accumulate genetic differentiation and establish distinct evolutionary identities before coming into contact as here exemplified with sections *Lobatae*, *Quercus*, *Cerris*, and *Ilex*. Once sympatry was established, these independently diverged lineages could therefore coexist within the same forest communities without being homogenized by gene flow, permitting the accumulation of (oak) species-rich assemblages. This scenario is in line with findings from Cavender-Bares et al. (2018), who stated that phylogenetic overdispersal, that is the co-occurrence of oak species from distinct sections in plant communities more than expected, occurs mainly at smaller spatial scales, whereas phylogenetic clustering occurs at larger spatial scales.

### Accuracy of distribution maps

An earlier map of global Fagaceae and oak distribution was part of a monumental work including ca. 1,000 maps prepared by three main authors with assistance from an additional 63 contributors (Meusel *et al*., 1965). Despite this remarkable effort, the maps in Meusel et al. (1965) contain several mistakes (Holub, 1966). Today, the prerequisites for producing accurate distribution maps of plant species and higher taxa differ markedly from those encountered by Meusel et al. (1965). Millions of occurrence records can now be retrieved from global databases such as GBIF and used to generate distribution maps. However, despite these advances, species distribution maps remain imperfect even today (Rocchini *et al*., 2011). These inaccuracies are because plant ranges are inherently dynamic due their ephemeral nature and are changing even more rapidly through human-mediated dispersal of seeds (for example, the occurrence of extensive oak stands in non-native Siberia).

Nevertheless, the updated section maps presented here are of great value as they are snapshots of oak distribution in the early 21^st^ century. In combination with the Köppen-Geiger climate zones, terrestrial biome charts and the paleomaps for the Paleogene and Neogene they also provide important information about biome shifts and climate niche evolution in oaks, which in turn provide important information for assessing the future direction of oak evolution.

A potential bias in the current maps arises from the fact that only species with at least 10 occurrence records left after data cleaning were included in the modelling procedure, which is necessary to achieve reliable models. However, this means that many rare and/or poorly documented species are not represented in the section maps. The species richness hotspots shown on the maps may therefore not accurately represent the true sectional species richness hotspots. For example, in section *Cyclobalanopsis*, occurrences from China may be better documented than those from South-East Asia. Further, occurrences from South-East Asia are possibly more often from highly endemic species that have been described relatively recently and are therefore still underrepresented on GBIF (e.g., Binh et al., 2021). As such, we suspect that there may be an additional, if not larger, species richness hotspot for section *Cyclobalanopsis* in South-East Asia.

## Conclusions

We compiled up-to-date distribution maps of the currently recognized 8 oak sections showing highly uneven distribution of richness peaks in the sections. Comparing the section maps with Köppen-Geiger climate type and terrestrial biome coverage, we found that climate types covering the greatest proportion of a section’s geographic distribution usually does not match the climate with the greatest species richness. Likewise, section-specific biome type coverage suggests niche shifts from closed to open or open canopy vegetation. While directionality of niche shifts, both climatic and ecological, cannot be predicted from modern patterns alone, our estimated ranges of the oak sections through the different epochs of the Cenozoic suggest that current ranges are the result of complex evolutionary history including intercontinental migrations. A long-standing hypothesis that modern oak species richness is partly the result of a history of sympatric parallel evolution and associated phylogenetic overdispersion is corroborated by our data. However, we find that millions of years of allopatric speciation in the early Cenozoic history of oak lineages might have been key to their later diversification and major radiations in sympatry.

## Acknowledgements

This work was funded by a grant from Vetenskapsrådet (grant no. 2021-05849).

## Author contributions

TD and KvZ designed the research. JB and KvZ compiled and generated the modern species and environmental data. TD compiled the fossil records data. JB modeled the species distributions and generated the modern section maps. KvZ generated paleo-maps and climate and biome classifications. TD and KvZ interpreted the results. KvZ and TD wrote the manuscript with contributions from JB.

## Data availability

The supplementary tables that support the findings of this study, as well as the data and R code required to reproduce the analyses are available for reviewers and will be made available upon acceptance.

## Supporting Information

Table S1. *Quercus* species list. Table S2. Fossil records.

Table S3. Fossil records (Mexico).

Figure S1. Species richness per *Quercus* section per Köppen-Geiger climate zone (detailed).

Figure S2. Performance of species distribution models.

Figure S3. Selected fossil images.

