## Supplementary material for "Updated global maps and paleobotanical records of the oak sections (genus Quercus) provide additional insights into their history of diversification": Fig. S

Supporting material: Figures S1-S3

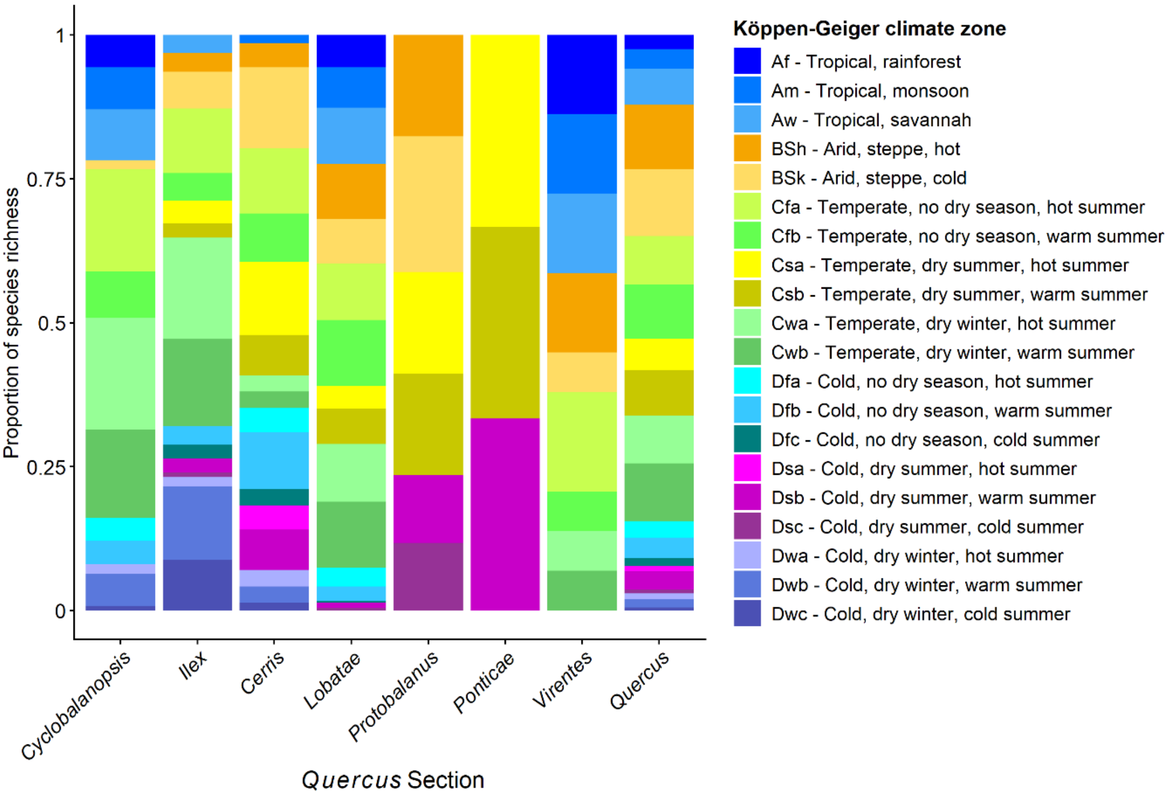


**Fig. S1**

Distribution of species richness per Quercus section per Köppen-Geiger climate zone. Note that species may occupy more than one climate zone, therefore the height of the coloured bars are proportional to the total of species counts per climate zone, not the total no. of species per section. Colour coding in (b) and (c) corresponds to the corresponding figure in Beck et al. (2023).

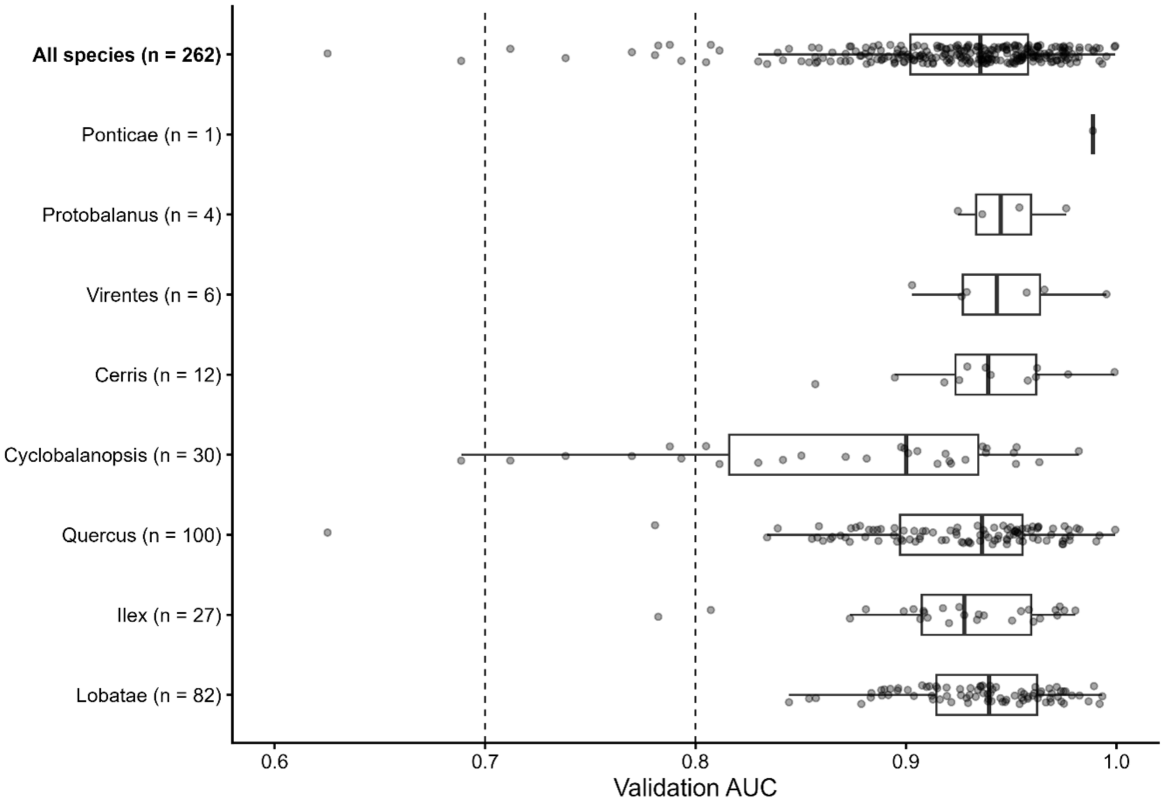


**Fig. S2**

Cross-validated predictive performance of the species distribution models. Points show the mean validation AUC across the four spatial cross-validation folds for individual species; boxplots show the median and interquartile range across all modelled species and within each Quercus section. Dashed vertical lines indicate AUC values of 0.70 and 0.80. Sample sizes indicate the number of fitted species models in each section.

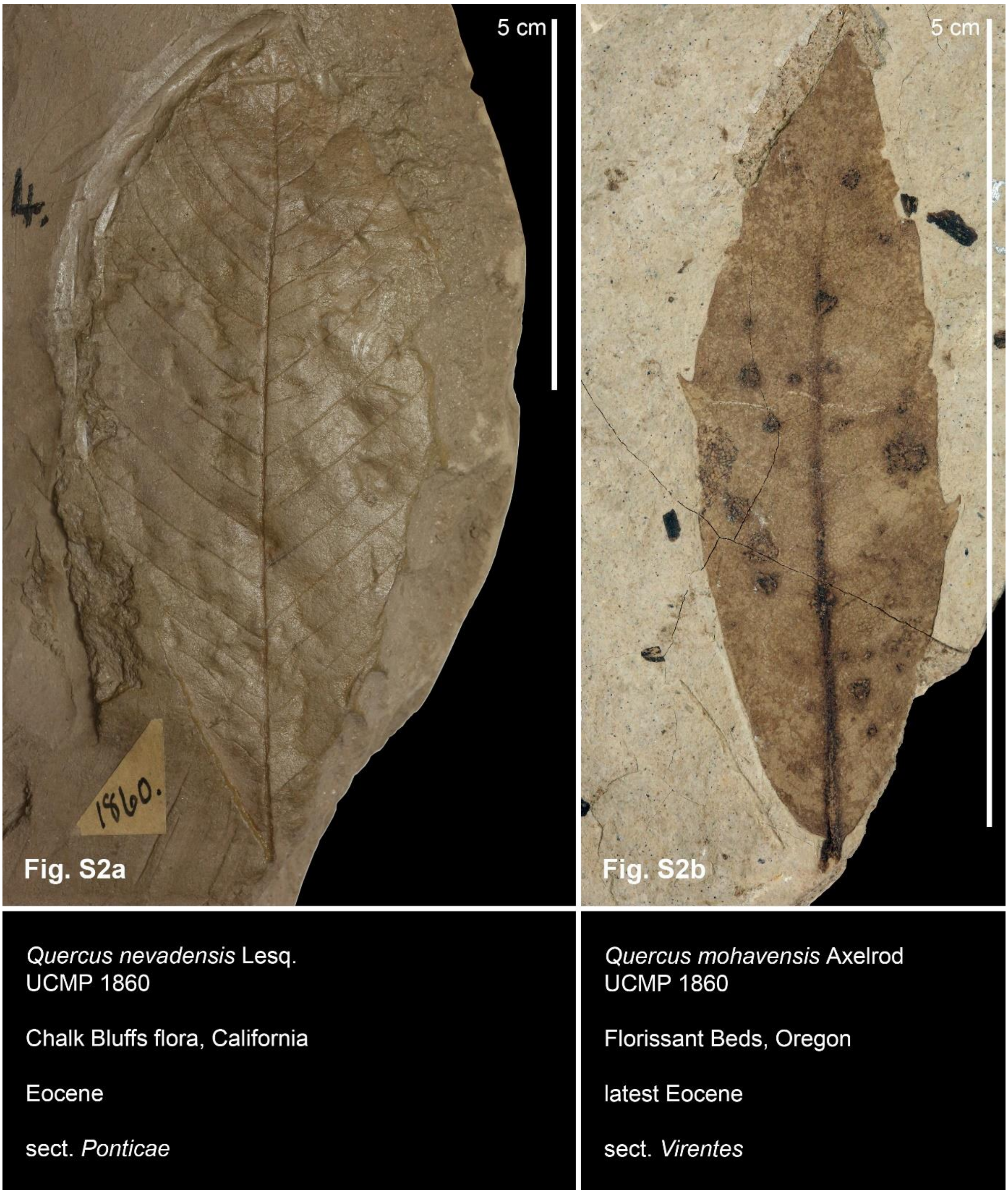


**Fig. S3**

Photographs of fossilized leaves of fossil species Quercus nevadensis Lesq., belonging to section Ponticae (a), and Quercus mohavensis Axelrod, belonging to section Virentes.
